# Interfacial Confinement Drives Robust Film Formation by *Pseudomonas aeruginosa*

**DOI:** 10.64898/2026.12.07.771864

**Authors:** Hannah K. Gedde, Li Tan, Chang-Hyeock Byeon, Parastoo Azadi, Ümit Akbey, Tagbo H.R. Niepa

## Abstract

*Pseudomonas aeruginosa* thrives in complex interfacial environments such as host–pathogen boundaries, industrial pipelines, and soil systems; however, how physical and chemical stresses at fluid interfaces govern bacterial material synthesis remains poorly understood. Here, we demonstrate that oil–water interfaces act as dynamic energetic landscapes that force *P. aeruginosa* to abandon canonical solid-surface biofilm mechanisms. Using three distinct matrix phenotypes (wild-type PAO1, alginate-overexpressing PAO1*mucA22*, and the clinical isolate PASL), exposed to high- and low-energy hexadecane and squalene oil phases, we couple multi-scale mechanical behavior to matrix composition and structural reorganization. High-stress boundaries drive the assembly of continuous viscoelastic materials with storage moduli higher than conventional biofilms, as well as greater strain-softening resilience. Crucially, compositional profiling reveals fluid boundaries drive *P. aeruginosa* away from canonical alginate secretion and toward glucose-rich Pel/Psl-like frameworks. Ultimately, these findings establish EPS-mediated mechanical restructuring as a primary coping mechanism for bacterial survival at fluid boundaries, which may render conventional therapeutics optimized for solid-surface biofilms ineffective against fluid interfacial bacterial films.

**Significance Statement:** While mucoid *P. aeruginosa* canonically secretes alginate exopolysaccharides during traditional biofilm development, we show that fluid oil-water boundaries force a complete shift in bacterial behavior. Upon interfacial confinement, *P. aeruginosa* remodels its matrix to favor a glucose-rich composition that is highly elastic. This discovery shows that physical stress can rewire microbial matrix assembly, offering key insights into how bacteria adapt to dynamic host and environmental fluid boundaries.

## Introduction

Fluid interfaces are energy-rich physicochemical landscapes that fundamentally govern the organization and behavior of colloidal particles across phases. By minimizing interfacial free energy, colloids spontaneously organize into structures with unique mechanical, chemical, and transport properties that are inaccessible in bulk phases (1–3). Interfacial phenomena have been extensively exploited in materials science to engineer functional colloidal materials (4), emulsions and foams (5, 6), self-assembled architectures (7), and nanostructured thin films (8) used in applications ranging from catalysis (9) and biosensing (10) to modern quantum dot display technologies (11). Growing evidence suggests that similar principles govern living systems, in which microorganisms function as active colloids that sense, remodel, and stabilize fluid interfaces by producing extracellular polymeric substances (EPS) (12, 13).

Unlike synthetic colloids, microorganisms actively respond to mechanical, thermodynamic, and chemical cues by coordinating growth, metabolism, and EPS production (14, 15) to construct multicellular living materials that provide mechanical stability, regulate nutrient transport, and protect against environmental stress (16, 17). Their ability to self-organize and continuously remodel in response to environmental cues distinguishes microbial living materials from conventional passive materials, positioning them as dynamic biological systems with programmable properties. Microorganisms produce a wide variety of materials optimized for adhesion (18), mechanical stability (16), water retention (19), host colonization (20), or interspecies interactions (21). Together, these systems illustrate that microorganisms have evolved diverse material-building strategies that generate distinct architectures and functions tailored to their physicochemical environments.

Among fluid interfaces, oil–water systems are particularly complex multiphase environments prevalent in natural, industrial, and health-related industries (22) where bacterial adsorption is largely irreversible, resulting in prolonged interfacial confinement (23). Once trapped, microorganisms actively remodel the interface by secreting extracellular materials that reinforce mechanical stability and delay emulsion coalescence (24). Crucially, fluid interfaces impose dual physical and chemical stresses on the organism. Beyond thermodynamic surface tension and spatial confinement, cells must directly confront chemical stresses from the interface material itself, such as hydrophobic toxicity, localized substrate reactivity, or oxidative oil-phase constituents (22). Decades of research have established that bacterial colonization of solid surfaces relies on canonical extracellular polysaccharides (such as Pel, Psl, and alginate in *Pseudomonas aeruginosa*) as the structural and protective backbone of traditional biofilms (25, 26). On solid substrates, these well-characterized EPS components govern film viscoelasticity, structural integrity, and resistance to antimicrobial treatments (27, 28). However, the behavior of bacteria at fluid interfaces remains fundamentally understudied. Fluid interfaces present a dramatically different energetic and chemical landscape. It remains unknown whether bacteria simply reorganize canonical solid surface-associated matrix components at fluid interfaces or if the energetic confinement and chemical stresses from the oil phase actively trigger the synthesis of specialized extracellular materials tailored to these dynamic boundaries. If fluid interfaces induce a fundamentally distinct matrix architecture, conventional therapeutic and antimicrobial treatments optimized for solid-surface-attached biofilms may prove ineffective in fluid interfacial environments. Here, we investigate how interfacial physical tension and chemical stress regulate extracellular material assembly by *P. aeruginosa*. Unlike conventional biofilm studies conducted on solid substrates or in nutrient-rich media that readily induce canonical EPS development, our experimental platform deliberately minimizes external nutrient availability. Cells are exposed to distinct oil-water interfaces where the hydrocarbon phase, either hexadecane or squalene, serves as both the sole carbon source and the source of material-specific interfacial stress. By establishing this simplified platform, we decouple interfacial physicochemical forces from nutrient-driven metabolic responses and directly examine how energetic and chemical landscapes direct matrix synthesis.

To probe these adaptive mechanisms, we systematically compare three *P. aeruginosa* strains with distinct matrix phenotypes: the standard laboratory model strain PAO1, its alginate-overproducing mutant PAO1*mucA22*, and the clinically derived mucoid cystic fibrosis (CF) isolate PASL. Using PAO1 and PAO1*mucA22* establishes a controlled baseline of known EPS production, which we can use to decipher how the clinical CF isolate adapts its matrix production in response to interfacial stresses. We quantify the evolution of interfacial films from initial adsorption through the development of mechanically reinforced living materials. We hypothesize that fluid interfaces are not passive substrates for microbial colonization but active energetic landscapes that direct extracellular matrix synthesis, promoting materials with distinct compositions and mechanical properties optimized to stabilize cells at fluid interfaces. By decoupling nutrient availability from interfacial energetics, this work establishes a quantitative framework linking interfacial confinement to microbial material assembly and advances our understanding of how living systems construct adaptive materials in response to physicochemical stress.

## Results

### Interfacial landscape governs bacterial film viscoelasticity

We established interfacial film assembly and mechanics using pendant drop tensiometry and dilatational interfacial rheology at both high-energy (hexadecane) and low-energy (squalene) oil-water interfaces with no added nutrients present (Fig. 1). During a 24-hour incubation period, bacteria adhere to the interface and secrete extracellular material, which decreases interfacial tension; thus, the time-dependent tension profile provides a dynamic measure of film formation. Following incubation, dilatational rheology measurements were performed to quantify interfacial viscoelastic properties of storage (*E’*) and loss (*E’’*) moduli. Both moduli were collected for a range of oscillation frequencies (0-1 Hz) to determine if the deformation caused detrimental effects on the film’s strength. Ultimately, frequency did not significantly affect the viscoelastic moduli of the films (*SI Appendix*, Fig. S2). Finally, the droplet was compressed to visually assess film integrity, morphology, and cohesion (*SI Appendix*, Fig. S3-4 and Movie S1-8). Figure 1 summarizes the IFT evolution and the resulting viscoelastic properties of the films formed by three strains of *P. aeruginosa*: PAO1 (wild type), PAO1*mucA22* (mucoid mutation), and PASL (mucoid clinical isolate).

**Figure 1.**
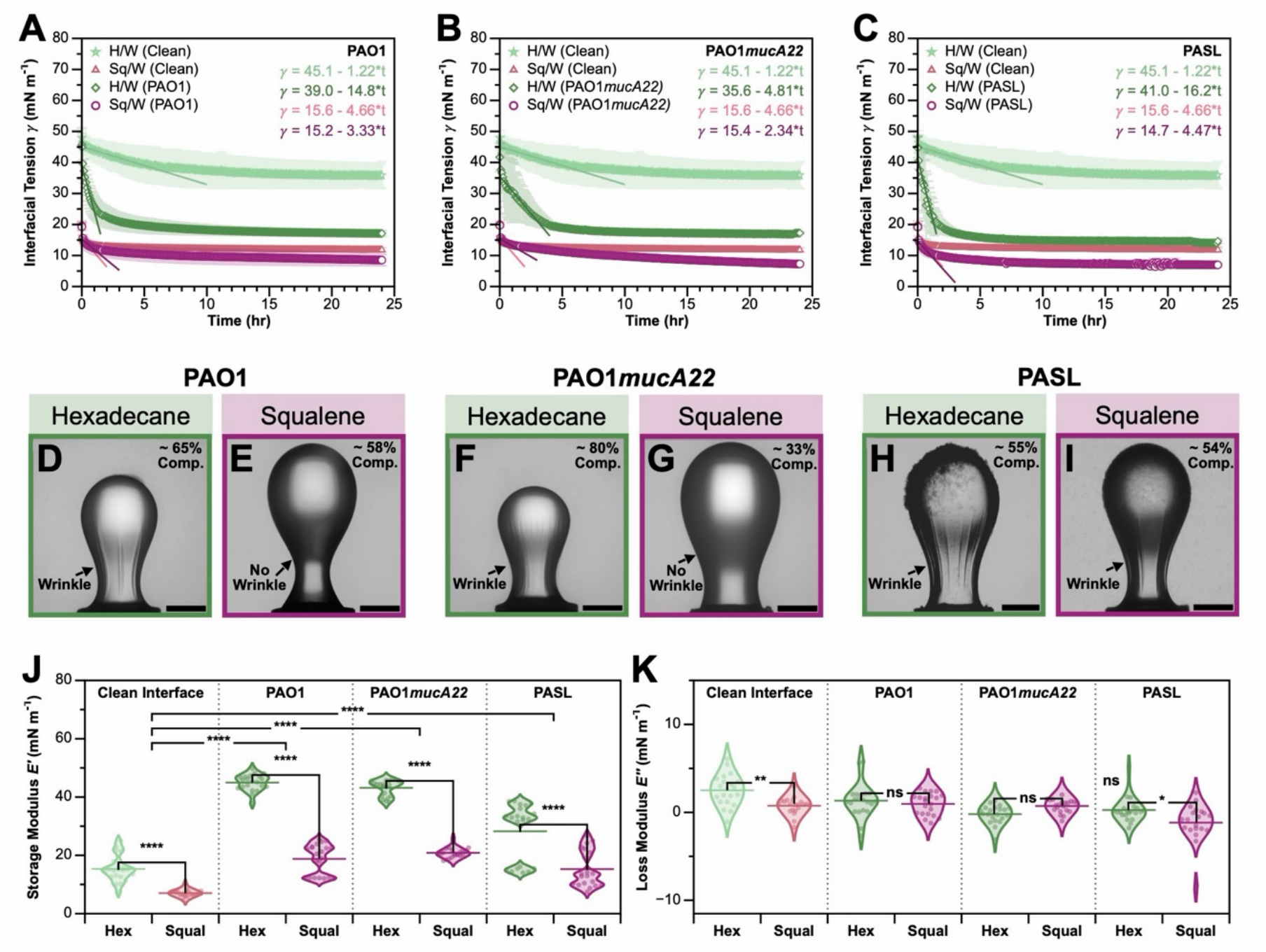
Interfacial characterization of films formed at oil-water interfaces. (A-C) Time-dependent interfacial tension (γ) measured via pendant drop tensiometry (n=3) with initial adsorption kinetics noted for PAO1 (A), PAO1mucA22 (B), and PASL (C). Shaded regions correspond to the standard deviation of the measurements. d-i) Representative droplet-compression images illustrate film cohesion and wrinkling behavior (SB: 1 mm) for hexadecane (green) and squalene (purple) interfacial films formed by PAO1 (D and E), PAO1mucA22 (F and G), and PASL (H and I). Percentages indicate the approximate compression of the droplet based on volume, with arrows pointing to regions where wrinkles are observed during compression. (J and K) Dilatational interfacial rheology showing storage (E’, J) and loss (E’’, K) moduli after 24 hours of film incubation (n=21). Violin plots show the distribution of measurements, with the horizontal line representing the mean. Error bars, mean ± s.d.

The initial baseline energy of the clean-oil water interface establishes the primary thermodynamic landscape for bacterial localization. At the hexadecane-water interface (*γ*_0_ ≈ 40 ± 4.3 mN m^-1^), a steep interfacial energy gradient establishes a deep thermodynamic trapping well. Bacteria adsorb largely irreversibly into this interface to minimize the system’s free energy, and this prolonged interfacial confinement prompts the cells to actively synthesize and secrete extracellular materials that form a cohesive film (23). This process is reflected in rapid initial adsorption rates across all strains within the first 5-8 hours (Fig. 1 *A-C*). Subjected to confinement at the high-tension interface, the cells create highly elastic (*E’* >> *E’’*) structures characterized by elevated storage moduli (*E’* ≈ 30-45 mN m^-1^) compared to the clean interface (*E’* ≈ 7-15 mN m^-1^), and exhibit pronounced mechanical wrinkling at the droplet neck upon compression (Fig. 1 *D, F, H*, and *J*). Conversely, the squalene-water interface presents a significantly reduced baseline tension (*γ*_0_ ≈ 12 ± 0.68 mM m^-1^), creating a shallower thermodynamic trapping well that weakens the driving force for adsorption and results in smaller adsorption slopes than the hexadecane interface (Fig. 1 *A-C*). This lower energy landscape also drastically limits the formation of elastic networks, with storage moduli ranging from 15-21 mN m^-1^. Under compression, droplets at the squalene interface show limited or no wrinkling along the interface (Fig. 1 *E, G, I*, and *J*). These trends align with other studies (3, 23, 29), which have demonstrated that the IFT profile and the viscoelasticity of the bacterial interfacial film are explicitly linked to the hydrophobicity and initial tension of the organic phase, with lower-energy oils often failing to induce strong interfacial film formation.

Comparing matrix phenotypes reveals that mucoidy alone does not dictate interfacial viscoelasticity. On rigid solid substrates, *P. aeruginosa* biofilm mechanics are largely governed by alginate overproduction resulting from loss-of-function *mucA* mutations (30). Because *mucA22* mutants are canonical alginate overproducers, we anticipated that PAO1*mucA22* would secrete an alginate-dominated matrix capable of altering film mechanics at the fluid interface. Surprisingly, PAO1*mucA22* exhibits tensiometric profiles, steady-state IFT values (*γ* ≈ 17 ± 0.40 mN m^-1^ in hexadecane; ≈ 8 ± 0.41 mN m^-1^ in squalene), and elastic moduli (*E’* ≈ 43 ± 2.7 mN m^-1^ in hexadecane; ≈ 21 ± 1.7 mN m^-1^ in squalene) virtually identical to the wild-type PAO1 (Fig. 1. *A, B*, and *J*). This demonstrates that a single-gene mucoid mutation is insufficient to alter fundamental viscoelasticity relative to reference strains, raising the question of whether alginate actually constitutes the primary structural scaffold at fluid interfaces.

In stark contrast, building from these laboratory models to the clinically evolved isolate, PASL displays a distinct adaptive response to interfacial confinement. Although PASL forms a somewhat less elastic network in hexadecane (*E’* ≈ 28 ± 9.6 mN m^-1^) compared to PAO1, it demonstrates a unique resilience to the low-energy squalene interface. PASL is the only strain capable of maintaining a cohesive network that undergoes visible wrinkling under compression in squalene (Fig. 1 *I*) despite its lower storage modulus in this condition (*E’* ≈ 15 ± 6.1 mN m^-1^). Across all conditions, storage moduli dominate loss moduli (*E’* >> *E’’*), confirming that, regardless of strain or oil substrate, the matured bacterial films behave predominantly as structured, elastic solids rather than viscous liquids (Fig. 1 *J* and *K*). The unique mechanical integrity of PASL under low-tension conditions suggests that clinical adaptation in multiphase host environments fosters specialized matrix assemblies, such as protein-rich or alternative polysaccharide scaffolds, that grant structural robustness absent in standard reference models (28, 31). The high-stress interfaces consistently drive the formation of stronger, more elastic films than low-stress conditions.

### High interfacial stress drives macroscopic emulsion persistence across phenotypes

The structural cohesion observed during single droplet compression suggests that these microscopic film mechanics directly influence bulk multiphase behavior, prompting us to evaluate how these interfacial viscoelastic properties translate into macroscopic emulsion stability. We evaluated oil-water persistence over a 10-day aging period under high-stress (hexadecane) and low-stress (squalene) conditions (Fig. 2). During emulsification, the intrinsic physical properties of the organic phase dictate initial droplet breakup and total system surface area. Hexadecane’s low bulk viscosity (∼3.5 mPa · s) allows fluid threads to snap quickly into relatively large initial emulsion droplets (Fig. 2 *A*). Conversely, squalene’s elevated bulk viscosity (∼12 mPa · s) resists mechanical shear, stretching the oil into thin filaments before breaking into fine, polydisperse droplets that increase the total surface area requiring matrix coverage (2) (Fig. 2 *B*). Although hexadecane’s lower density (∼0.77 g cm^-3^) generates an upward buoyancy force pushing the larger droplets together, high baseline interfacial stress pins bacterial cells and matrix against the oil boundary, creating a contiguous elastic shield that completely prevents coalescence (Fig. 2 *A*). Consequently, hexadecane emulsions exhibited remarkable kinetic persistence, maintaining constant volume fractions over 10 days across all strains.

**Figure 2.**
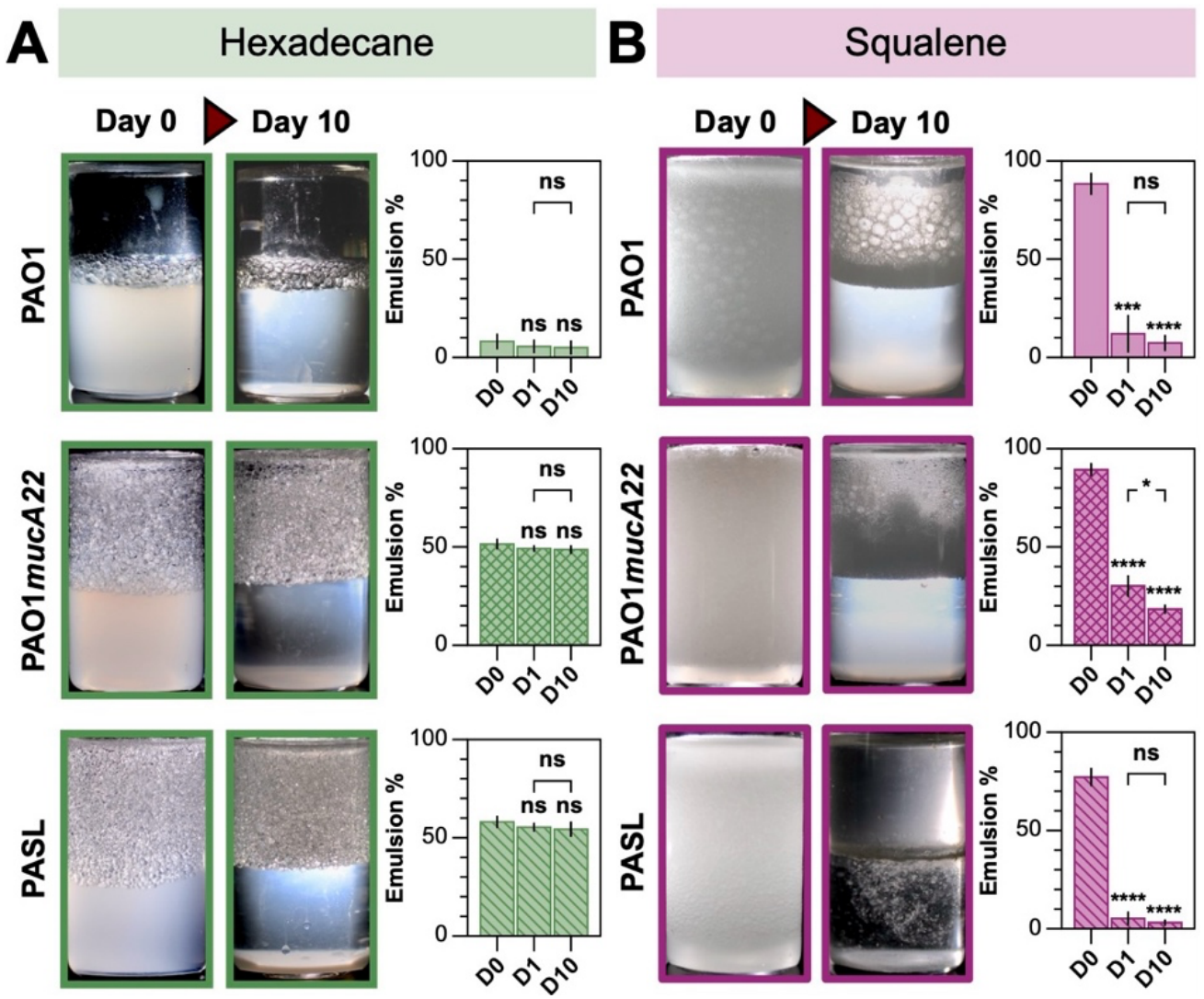
Emulsion stability of bacterial cell suspensions mixed with oil. Representative images and corresponding quantitative measurements of emulsion volume over 10 days for PAO1, PAO1mucA22, and PASL emulsions prepared with (A) Hexadecane and (B) squalene (n=3). Photographs show emulsions immediately after 48-hour incubation (Day 0) and after 10-day static storage (Day 10). Bar graphs quantify emulsion volume as a percentage of the total volume on Day 0, Day 1, and Day 10. Error bars, mean ± s.d.

Phenotypically, matrix secretion dictates total interfacial coverage in this high-tension regime. Wild-type PAO1 stabilizes emulsions at a modest emulsion fraction (∼5-8%), yet this phase remains completely intact over the 10 days (Fig. 2 *A*). When PAO1 overproduces a mucoid film, as in the PAO1*mucA22* strain, emulsion creation is enhanced to ∼49-51%, while the clinical isolate PASL achieves ∼54-58%. Although *mucA22*-driven matrix overproduction does not increase single-droplet film elasticity over the wild type, bulk emulsification shows that increased matrix output expands the total interfacial surface area that can be shielded. PASL matches this high-volume stabilization, indicating that evolutionary adaptation in host environments fosters matrix yields comparable to engineered mucoid models.

In contrast, squalene emulsions undergo severe phase separation within one day across all strains, collapsing from the initial volume fractions of ∼80-90% to less than 15% by day 1 and less than 10% by day 10 (Fig. 2 *B*). Because low baseline interfacial stress fails to induce a high-modulus protective matrix or drive dense packing of bacteria at the interface, the film cannot coat squalene’s vast, viscosity-induced surface area. Ultimately, these macroscale results confirm that while a high-stress fluid interface drives even weak bacterial matrices to form stable, protective films, a low-stress interface lacks this physical reinforcement. Consequently, long-term emulsion stability becomes entirely dependent on the bacteria’s ability to dynamically regulate matrix composition in response to environmental stress.

### Interfacial cell viability and film mechanics function as decoupled dynamics

While emulsion persistence demonstrates that high interfacial stress forces bacteria to assemble robust protective barriers, it remains unclear whether these viscoelastic films are built by metabolically active cells or driven by interface-induced physiological stress. To determine how bacterial viability is induced by interfacial confinement, cell populations with intact emulsion layers were evaluated using dual-fluorescence staining (SYTO 9 for total biomass; propidium iodide (PI) for membrane-compromised cells) and 3D image segmentation (Fig. 3 and *SI Appendix*, Fig. S5). Rather than demonstrating a simple relationship where high interfacial stess dictates cell death, viability profiles reveal that membrane integrity reflects a balance between interface-induced stress (either chemical or physical) and intrinsic physiological resistance. Wild-type PAO1 maintained high viability in both oils, with live cells constituting ∼80% of the population at both hexadecane and squalene interfaces, alongside minimal dead cell accumulation (∼20 %) (Fig. 3 *A*). This sustained viability suggests that PAO1 possesses an outer-membrane architecture or extracellular matrix capable of buffering against both physical tension and chemical exposure at the interface.

**Figure 3.**
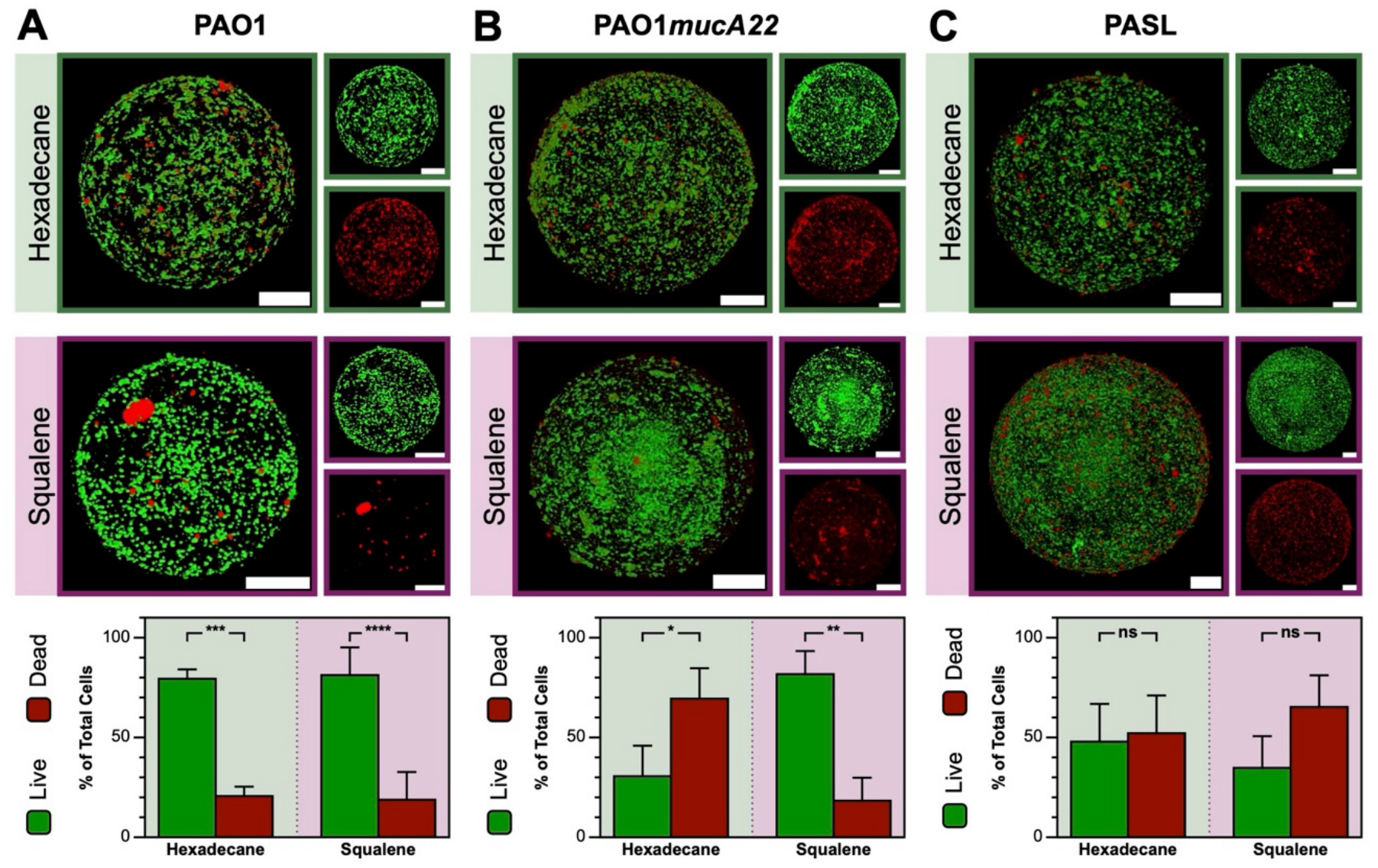
Viability of P. aeruginosa strains associated with hexadecane- and squalene-water interfaces. Representative confocal microscopy images of (A) PAO1, (B) PAO1mucA22, and (C) PASL in emulsions of hexadecane (top) or squalene (middle). Overall cells are shown in green, while membrane-compromised cells are depicted in red, with individual fluorescence channels shown in the adjacent panels. The corresponding bar graphs (bottom) show the percentages of live and dead cells at the oil-water interface (n=3). SB: 40µm. Error bars, mean ± s.d.

In contrast, PAO1*mucA22* displayed severe membrane disruption at the hexadecane-water interface, where dead cells dominated the population (∼70 %), whereas exposure to squalene completely reversed this profile to ∼80% live cells (Fig. 3 *B*). This dynamic shift indicates that while EPS secretion promotes surface accumulation, it does not inherently protect cells from the high-energy interface. Instead, high baseline tension and oil toxicity at the hexadecane interface induce localized cell lysis or membrane disruption in PAO1*mucA22*. Crucially, rather than weakening the film, this released extracellular material and membrane-compromised biomass act as static particulate matter that reinforces interfacial elasticity and stabilizes macroscopic emulsions (24, 32) (Fig. 1 and Fig. 2). Conversely, PASL maintained no statistically significant differences (ns) between live and dead cell percentages across either oil phase, maintaining near-equal proportions (35-65 %) of live and dead cells, demonstrating a physiological resistance to the fluid boundary that PAO1*mucA22* may not possess.

Squalene consistently supported higher live-cell percentages across all strains, confirming that physical interfacial stress dominates chemical toxicity in driving bacterial membrane damage in this case. Although squalene degradation products can exert cytotoxic oxidative stresses in cellular environments, its low baseline interfacial tension imposes minimal mechanical stress on the bacterial cell envelope, rendering squalene a physically milder microenvironment during film assembly. However, high cellular viability does not guarantee film robustness or emulsion persistence. Although wild-type PAO1 maintained high viability at both interfaces (∼80%), it exhibited minimal interfacial film formation and low emulsion yield (Fig. 1-3). Conversely, PAO1*mucA22* generates persistent emulsions in hexadecane despite severe population mortality. These findings suggest that viability alone is insufficient to drive interfacial film assembly, as living biomass does not directly equate to more functional material. Thus, interfacial film robustness and cell viability represent distinct, but coupled outcomes of interfacial stress. However, fully resolving how these microscopic cell-particle networks govern film integrity requires evaluating their structural evolution beyond the two-dimensional fluid plane.

### Morphological and mechanical differences distinguish interfacial films from conventional biofilms

We extracted macroscale bulk films after 48 hours from oil-water interfaces and compared them alongside conventional solid-surface biofilms and planktonic cells using scanning electron microscopy (SEM) and bulk shear rheology (Fig. 4). Wild-type PAO1 was excluded from macroscale extraction due to its minimal interfacial film yield. Across both mucoid strains, visual inspection and SEM topologies confirm that fluid interfaces (Fig. 4 *E-H*) induce structural phenotypes distinct from surface-bound biofilms (Fig. 4 *B* and *D*). Conventional biofilms grown on nutrient-rich media form cell-dense, highly packed cellular aggregates anchored within a localized EPS scaffold (Fig. 4 *B* and *D*). In contrast, fluid interfacial growth subject to nutrient-limited conditions shifts bacterial metabolism away from cellular proliferation and toward EPS synthesis, generating continuous, EPS-dense matrices where bacterial cells are sparsely dispersed across the network (Fig. 4 *E-H*). This structural shift establishes that interfacial films represent a unique material class optimized for a fluid interfacial boundary and distinct from cell-dense solid-surface biofilms.

**Figure 4.**
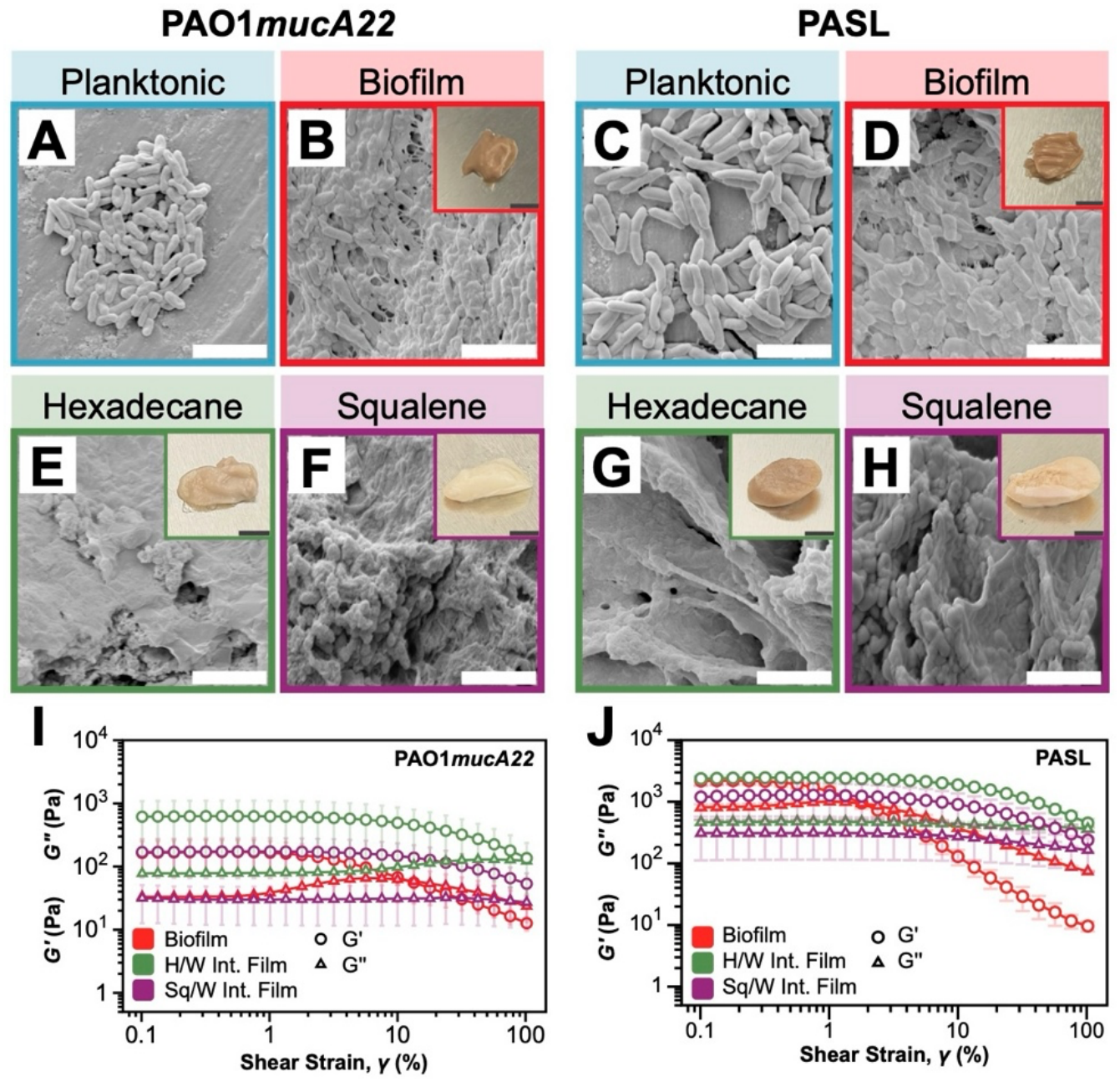
Morphological and bulk-shear rheological characterization of films for PAO1mucA22 and PASL oil-water interfacial films. (A-H) Representative scanning electron microscopy images of macroscopic images of recovered bulk films (inset) produced by (A, B, E, and F) PAO1mucA22 and (C, D, G, and H) PASL in planktonic culture (blue), solid-surface-attached biofilm (red), and at hexadecane (green) and squalene (purple) oil-water interfaces for 48 hours before collection (SB: 5mm). SEM images have SB: 3 µm, and inset bulk images have SB: 5 mm. (I, and J) Strain-dependent bulk rheological data showing bulk or shear storage (G’, circles) and loss (G’’, triangles) moduli for PAO1mucA22 (I) and PASL (J) hexadecane and squalene interfacial films (H/W int. film, Sq/W int. film, respectively) plotted as a function of applied shear strain (γ) (n=3). Error bars, mean ± s.d.

Visual inspection and SEM characterization reveal distinct topological features between strains and fluid environments. At the hexadecane interface, PAO1*mucA22* forms a smooth, opaque, and relatively uniform film (Fig. 4 *E inset*) that exhibits a compact “blanket-like” film over a porous network under SEM (Fig. 4 *E*). Under squalene exposure, this matrix transitions to a semi-translucent, smooth film that retains noticeable excess oil held within the matrix (Fig. 4 *F inset*) and a more porous, loosely organized structure (Fig. 4 *F*). The clinical isolate PASL demonstrates consistently dense, textured bulk films at both interfaces (Fig. 4 *G* and *H*). The corresponding SEM images of the PASL film from both interfaces reveal a dense, fibrillar network that differs substantially from the organization of the PAO1*mucA22* film (Fig. 4 *E* and *F*). These topological variations demonstrate that the physical and chemical nature of the oil phase directly modulates matrix organization, shifting film architecture from tightly packed contiguous sheets under high stress to more open, porous networks under low stress.

Bulk oscillatory shear strain sweeps (*γ* = 0.1-100%) quantify how these structural assemblies translate into macroscale mechanical performance, complementing 2D interfacial rheology by probing how the material resists shear deformation across a three-dimensional volume rather than an in-plane fluid boundary (Fig. 4 *I* and *J*). While dilatational viscoelasticity (*E’, E’’*) quantifies surface stress during area compression and expansion of components constrained directly to a fluid-fluid boundary, bulk shear rheology characterizes the total 3D volume of a macroscopic material by applying shear stress over the entire sample volume to quantify bulk storage and loss moduli (*G’, G’’*). Across all conditions, bulk storage moduli (*G’*) remain consistently above loss moduli (*G’’*), confirming that extracted interfacial films behave as viscoelastic materials with more solid-like characteristics. Interfacial films show greater mechanical resilience to strain than conventional biofilms. At low strain (*γ* < 1%), surface biofilms exhibit baseline elasticity (*G’* ≈ 164 ± 87 Pa in PAO1*mucA22*; *G’* ≈ 2182 ± 315 in PASL), but their storage moduli drop as shear strain increases, signaling early structural yield and strain-softening behavior. In contrast, interfacial films sustain elevated moduli across a broader linear viscoelastic region, yielding peak elasticities higher than biofilms under hexadecane exposure. Furthermore, bulk film mechanics mirror stress-dependent trends established at the single-drop level through interfacial rheology and macroscopic emulsion persistence (Fig. 1 and Fig. 2). Matrices synthesized under the high-stress hexadecane condition yield a higher elastic modulus (*G’* ≈ 136-614 Pa for PAO1*mucA22*; *G’* ≈ 451-2,371 Pa for PASL) than films grown in the low-stress squalene environment (*G’* ≈ 53-170 Pa for PAO1*mucA22*; *G’* ≈ 240-1,192 Pa for PASL).

These mechanical and morphological trends suggest that interfacial confinement acts as a key regulator of matrix organization. High interfacial stress at the hexadecane boundary likely restricts the spatial expansion of hydrophobic matrix components into the organic phase, forcing polymer networks into a compressed, highly crosslinked sheet that promotes efficient polymer packing and maximizes bulk viscoelasticity. Conversely, the lower baseline tension and branched structure of squalene present a compliant boundary. Allowing synthesized matrix polymers to extend and hydrate into a third dimension can induce localized hydration gradients and network swelling, which, similar to structural defects described in bacterial pellicle wrinkling and buckling mechanics (32, 33), lower macroscopic storage moduli. The greater structural resilience displayed by PASL under low stress likely reflects a fundamental difference in EPS composition. Clinical isolates often rely on structurally redundant, hydrophobic exopolysaccharides (such as Pel and Psl) and adhesive proteins rather than purely hydrophilic, swelling-prone polysaccharides such as alginate (31). Ultimately, these distinct viscoelastic profiles indicate *that P. aeruginosa* dynamically tailors its extracellular matrix architecture to external physical stress, underscoring the need to resolve the underlying biochemical composition of these interfacial materials.

### Interfacial confinement remodels matrix composition into distinct materials

To resolve the molecular mechanisms underlying the physical and mechanical trends we observe in fluid interfacial films, we performed ^13^C cross-polarization magic angle spinning (CPMAS) solid-state NMR (ssNMR) spectroscopy analysis and gas chromatography-mass spectrometry (GC-MS) glycosyl analysis on extracted interfacial matrices (Fig. 5). Planktonic and solid-surface biofilm controls grown under nutrient-rich conditions established baseline composition across protein, lipid, aliphatic (10-50 ppm) and carbohydrate (65-110 ppm) regimes, as we previously characterized (34, 35) (Fig. 5 *A* and *B*). The observed spectral profile of our solid-surface biofilm control aligns with established ^13^C ssNMR signatures for *P. aeruginosa* biofilms (36, 37), validating our baseline material. Profoundly, transitioning from an air-solid boundary to a fluid-fluid oil interface induces major compositional deviations from this established baseline, showing that interfacial confinement forces bacteria to actively synthesize a distinct material.

**Figure 5.**
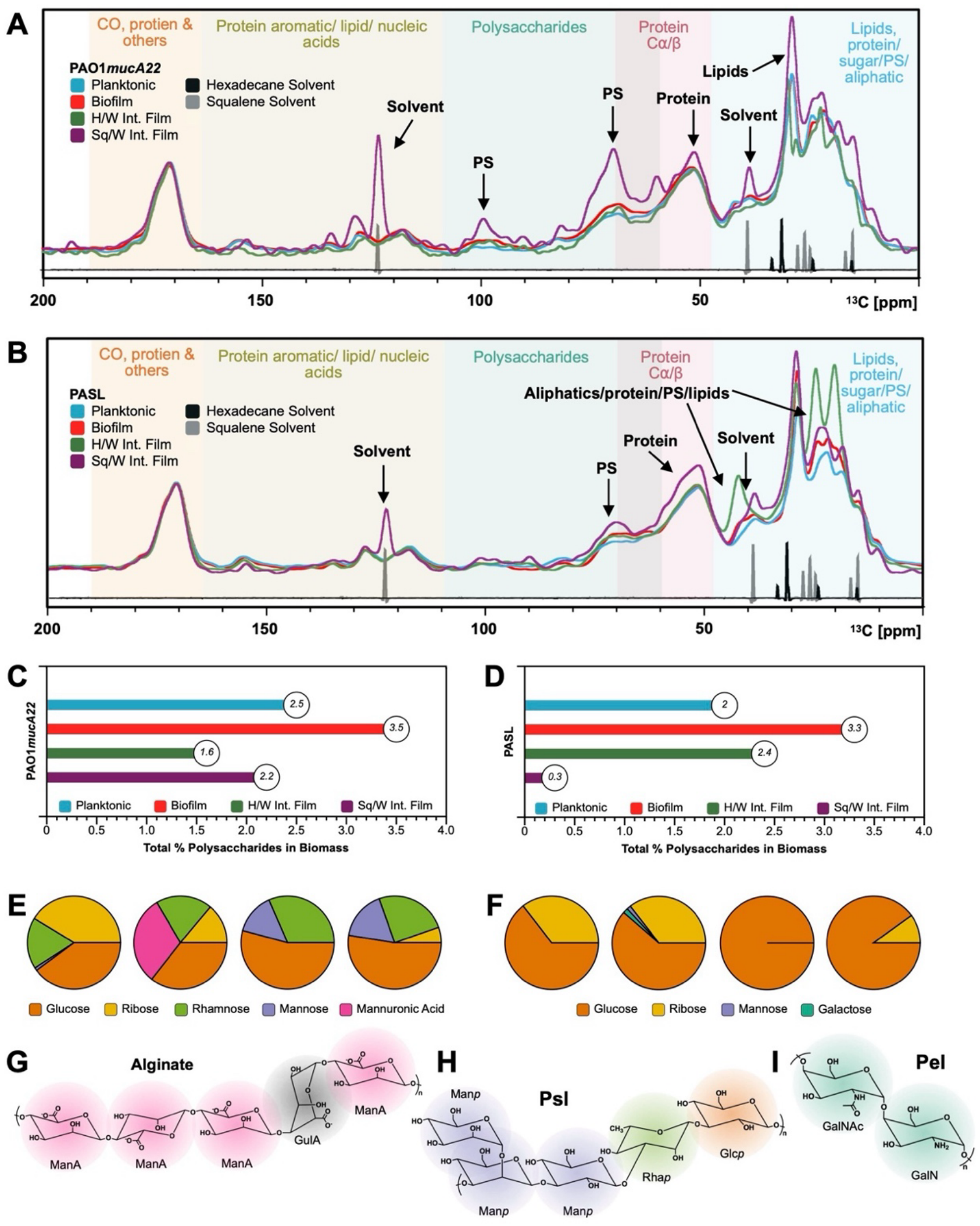
Bacterial film compositional analysis and common polysaccharide structures. (A and B) 13C CPMAS solid-state Nuclear Magnetic Resonance (ssNMR) spectra for PAO1mucA22 (A) and PASL (B) under planktonic, biofilm, hexadecane-associated interfacial film (H/W int. film), and squalene-associated interfacial film (Sq/W int. film) conditions. Spectral regions are assigned to major chemical classes, including proteins, nucleic acids, polysaccharides, and lipids, with arrows indicating major compositional differences. (C-F) Gas Chromatography Mass Spectrometry (GC-MS) glycosyl composition for PAO1mucA22 (C and E) and PASL (D and F) at each condition is shown as the percent of total biomass consisting of polysaccharides (C and D) and the relative mass percentage of each detected monosaccharide (F and F). (G-I) Representative structures of common polysaccharide components of P. aeruginosa extracellular polymeric substances: (G) alginate, composed primarily of mannuronic acid (ManA) and guluronic acid (GulA); (H) Psl, composed of mannose (Manp), rhamnose (Rhap), and glucose (Glcp); and (I) Pel, composed of N-acetylgalactosamine (GalNAc) and N-galactosamine (GalN).

The ^13^C CPMAS ssNMR spectra (Fig. 5 *A* and *B*) suggest compositional changes as the matrix transitions from the high-stress hexadecane to the low-stress squalene boundaries. Sharp cross-peaks at ∼40 and ∼125 ppm represent trapped, non-purifiable solvent (hexadecane and squalene oil) molecules in the samples rather than cellular modifications, with solvent-specific resonances at ∼15, 24, 31, and 33 ppm and ∼17, 28, 41, and 125 ppm for squalene. For PAO1*mucA22* (Fig. 5 *A*), solid-surface biofilms exhibit an elevated carbohydrate intensity (65-110 ppm) relative to planktonic controls, matching expected polysaccharide production on agar. The hexadecane film spectra closely mirror this biofilm cross-peak pattern and intensity. Under squalene exposure, however, carbonyl-normalized spectra demonstrate broad intensification across aliphatic, protein, and lipid regimes (10-40 ppm), alongside a substantial increase in carbohydrate signals (65-110 ppm) with distinct additional peaks at ∼60, ∼70, and ∼100 ppm.

The clinical isolate PASL exhibits a distinct compositional response (Fig. 5 *B*). In hexadecane, PASL matrices match overall biofilm EPS composition in the polysaccharide region but uniquely display intense, non-solvent peaks in aliphatic and lipid-associated regions (∼20, 23, 43, 45 ppm) that are absent in PAO1*mucA22*. In squalene, PASL shows enhanced signal across 45-110 ppm, driven by an increase in carbohydrate (65-110 ppm) and lipid (∼30 ppm) relative abundances, as well as a protein (45-65 ppm) peak that exceeds the carbohydrate peak at ∼70 ppm. When compared together, squalene-derived films from PAO1*mucA22* and PASL deviate in the polysaccharide and protein regions (50-110 ppm). PAO1*mucA22* exhibits roughly similar abundance peaks in those two regions with additional peaks at ∼60 ppm and ∼100 ppm, whereas PASL exhibits a much larger protein peak between ∼40-60 ppm than the polysaccharide peak at ∼70 ppm. These differences are evidence that each strain has developed a unique response to interfacial confinement, as reflected in the composition of its films.

To identify the specific matrix polysaccharides driving these spectral shift, GC-MS glycosyl analysis was performed on extracted films (Fig. 5 *C-F*). In *P. aeruginosa*, major EPS components such as Pel, Psl, alginate, and eDNA have ^13^C-NMR chemical shifts in the range of 20-110 ppm (38), similar to our results. Structurally, Psl consists of mannose, rhamnose, and glucose residues (Fig. 5 *G*), and alginate contains mannuronic acid and guluronic acid (Fig. 5 *H*). The composition of Pel has been disputed in the literature, as it was originally suspected to be a glucose-rich polysaccharide (39), whereas subsequent structural analyses demonstrated that it is instead composed primarily of partially deacetylated galactosamine (GalN) and N-acetyl galactosamine (GalNAc) residues, with little or no glucosamine present (Fig. 5 *I*) (40). Ribose, another sugar found in bacterial films, is associated with extracellular RNA (eRNA), that complexes with eDNA to enhance film viscoelasticity (41).

Under standard planktonic growth, the mucoid mutant PAO1*mucA22* yields a total carbohydrate fraction of 2.5 mass % rich in ribose alongside rhamnose and glucose (Fig. 5 *C* and *E*). In solid-surface biofilms, total polysaccharide yield increases to 3.5 mass %, dominated by a large mannuronic acid fraction (∼31 mass %) as expected from *mucA22*-driven alginate secretion (30). Crucially, when forced onto oil-water interfaces, total polysaccharide production drops (1.6 mass % in hexadecane; 2.2 mass % in squalene), mannuronic acid is suppressed below detection limits, and ribose levels decrease. Instead, the interfacial matrix undergoes a total compositional reorganization, shifting toward a neutral framework dominated by glucose (∼52-54 mass %) and rhamnose/mannose subunits (∼25-31 and ∼14-17 mass %, respectively). The clinical isolate PASL displays a parallel metabolic redirection (Fig. 5 *D* and *F*). PASL planktonic (2.0 mass % total polysaccharide) and biofilm (3.3 mass %) samples contain substantial ribose (∼35 mass %) and glucose (∼61-64 mass %). Fluid interfacial confinement drives an oil-specific shift, with total polysaccharide content reaching 2.4 mass % in hexadecane and dropping to 0.3 mass % in squalene. Despite total yield variations, PASL shifts its carbohydrate composition almost entirely to glucose, with 100 mass % of the hexadecane film and 90 mass % of the carbohydrates present in the squalene film being glucose, similar to the uptick in glucose levels seen in the PAO1*mucA22* interfacial films. This heightened glucose expression and the complete absence of mannuronic acid/alginate point to a profound divergence between genetic signaling and physical material output at fluid interfaces.

Although PASL and PAO1*mucA22* strains represent entirely distinct genetic backgrounds, both mucoid strains converge on secreting neutral, interface-compatible glucose-, ribose-, and rhamnose-rich polysaccharides (such as Pel and Psl) rather than hydrophilic alginate. This aligns with transcriptomic profiles of mucoid *P. aeruginosa*, where clinical strains upregulate alginate-associated genes under interfacial confinement, but this response is dwarfed by the heavy upregulation of *pel* and *psl* pathways (42). Furthermore, both strains preserve a higher ribose fraction at the squalene interface than in hexadecane (Fig. 5 *E* and *F*). We hypothesize this divergence is driven by the chemical instability of squalene over time. Unlike inert, fully saturated hexadecane, squalene contains six double bonds, rendering it highly susceptible to photo- and autoxidation in oxygen-rich, light-exposed laboratory environments (43, 44). The resulting degradation products may alter local interfacial tension or induce cellular oxidative stress, potentially prompting cell death, increased eDNA release, and an elevated ribose signature. However, further chemical and viability analyses are required to confirm this mechanism. Ultimately, GC-MS and NMR characterization confirm that fluid interfaces force *P. aeruginosa* to synthesize materials that are compositionally distinct from conventionally studied solid-surface biofilms.

## Discussion

This work demonstrates that *Pseudomonas aeruginosa* does not simply form a conventional biofilm at fluid interfaces. It builds a distinct living material shaped by the interfacial environment itself. Across reference strains (PAO1), mucoid mutants (PAO1*mucA22*), and clinical isolates (PASL), film mechanics and emulsion stability depend on both strain phenotype and the level of interfacial stress, showing that the fluid boundary actively directs film assembly to stabilize the droplets against coalescence. Crucially, the film functions independently of cellular viability, showing that its mechanical properties arise from the matrix rather than from living cells alone. Although morphologically distinct from surface-attached biofilms, these interfacial films achieve comparable strength while exhibiting superior resilience to shear strain. Compositional analyses confirm that interfacial films differ from both planktonic cells and biofilms in polysaccharide, lipid, and protein content, shifting the matrix away from canonical alginate dominance and toward a glucose-rich polysaccharide framework, suggesting that fluid interfacial confinement triggers specific matrix remodeling, likely as an adaptation to continuous deformation at the interface.

These findings reshape our understanding of microbial adaptation at multiphase interfaces and highlight broad translational opportunities. Clinically, the complete suppression of alginate at fluid boundaries may explain why conventional muco-active therapies often fail in multiphase host environments, such as cystic fibrosis airway-surfactant interfaces, underscoring the need for targeted therapies that disrupt neutral glucose tethers and dislodge hydrophobic matrix anchors. From an industrial and environmental perspective, decoding how interfacial stress regulates matrix composition provides precise design principles for engineering living materials. By controlling interfacial stress, researchers can either remove protective bacterial coatings during hydrocarbon bioremediation or program living microbial emulsions to self-assemble into responsive 3D structural gels for advanced biotechnology applications. Because fluid boundaries represent a pervasive biological niche, this stress-driven framework extends beyond *P. aeruginosa*, positioning interfacial matrix adaptation as a universal coping mechanism across diverse opportunistic pathogens.

## Materials and Methods

### Microbial Cultivation

*Pseudomonas aeruginosa* strains PAO1 (wild-type), PAO1*mucA22* (mucoid mutant), and PASL (clinical mucoid isolate) were cultivated in Lysogeny Broth (LB, 1% wt./vol NaCl, 1% wt./vol tryptone, 0.5% wt./vol yeast extract) at 37°C with shaking at 200 rpm (14). Cultures were harvested at stationary phase (overnight for PAO1 and PAO1*mucA22*; 36-48 h for PASL). Growth kinetics and optical density (OD600) to viable cells were determined using a BioTek Cytation 5 plate reader (Agilent) and an Evolution One UV-Vis Spectrophotometer (Thermo Scientific), respectively (*SI Appendix*, Fig. S1).

### Preparation of Interfacial Films and Oil-Water Emulsion Stability

Overnight cultures were washed, resuspended in 145 mM NaCl, and adjusted to OD600 = 0.6 (emulsion stability) or OD600 = 1.2-1.6 (film collection). Equal volumes of cell suspension and oil (hexadecane or squalene; TCI America) were rotated at 60 rpm using the Grainger Glas-Col Tube Rotator for 48 h in scintillation vials to promote interfacial film formation. Emulsion volume fraction was monitored over 10 days via hourly digital images (Canon EOS Rebel T7 camera and EOS Utility software) and quantified using ImageJ Fiji (v2.16.0) (*SI Appendix*, Eq. S1). To collect purified interfacial films, rotated emulsions were centrifuged at 12,000 rpm for 15 min to remove planktonic cells, and the resulting emulsion layer was repeatedly centrifuged at 15,000 rpm for 10 min to remove excess oil and planktonic cells not attached to the interface.

### Pendant Drop Tensiometry and Dilatational Interfacial Rheology

Dynamic interfacial tension and dilatational rheology were measured using an Attension Theta Flow Optical Tensiometer (Biolin Scientific). Oil droplets (20 µL) were formed from an inverted needle submerged in cell suspension (OD600 = 0.1 in 145mM NaCl) and aged for 24 h. Interfacial tension (γ) was derived via automated drop shape analysis fitted to the Young-Laplace equation (*SI Appendix*, Eq. S2) (45). Dilatational viscoelasticity was measured by applying sinusoidal volume oscillations (1% area amplitude, ∼5% strain, 0.05-1.0 Hz; *SI Appendix*, Fig. S2) to calculate dynamic storage (*E’*) and loss (*E’’*) moduli (45, 46). Droplet compression was performed post-oscillation to visually evaluate film mechanical integrity (*SI Appendix*, Fig. S3-4 and Movie S1-8).

### Electron Microscopy

Samples (planktonic cells, agar-grown biofilms, and collected emulsion films) were fixed in 4% paraformaldehyde and 0.1% glutaraldehyde in PBS and post-fixed with 1% osmium tetroxide for 1 h. Hexadecane films were dehydrated through a graded ethanol series (30-100%) and chemically dried with hexamethyldisilane (HMDS). To eliminate residual oil artifacts, squalene samples received an additional 100% isopropanol wash prior to HMDS treatment (47). Samples were mounted on titanium coupons, sputter-coated with ∼4 nm platinum, and imaged on a Tescan Mira 3 SEM at 5 kV.

### Confocal Laser Scanning Microscopy and AIVIA Software

Emulsion droplets were stained using the LIVE/DEAD™ BacLight™ Bacterial Viability Kit (SYTO 9 / Propidium Iodide) and imaged using a Leica confocal laser scanning microscope equipped with a water-immersion objective under consistent acquisition settings. High-resolution 3D Z-stacks were processed in AIVIA software (Leica Microsystems) to generate mesh volumes live and dead populations. Cell surface densities (cells mm^-2^) were calculated by dividing total mesh volumes by SEM-derived single-cell volumes (*SI Appendix*, Fig. S5) and normalizing to the droplet surface area.

### Bulk Rheology

Interfacial film samples (0.15 g) were loaded onto an Anton Paar MCR 702e rheometer equipped with a 20 mm parallel plate (0.4-1 mm gap). Oscillatory amplitude sweeps (0.1% to 100%, 1 rad s^-1^) to determine bulk storage (*G’*) and loss (*G’’*) moduli (48). Steady shear flow curves (0.1-500 s^-1^) were measured to determine shear-dependent viscosity (*SI Appendix*, Fig. S6).

### Nuclear Magnetic Resonance Spectroscopy

Solid-state ^13^C NMR (ssNMR) spectra were acquired under magic-angle spinning (MAS) on a 750 MHz Bruker Avance III spectrometer using a 3.2 mm low-temperature triple-resonance probe. Dried samples were spun at 10 kHz MAS with the sample temperature set to 275 K (approximately ambient at the sample). ^1^H and ^13^C pulse widths were optimized to 3.3 µs and 5 µs, respectively, and cross-polarization (CP) was performed with a 1 ms contact time using a 70–100 % linear amplitude ramp on the proton channel. During acquisition, high-power proton dipolar decoupling was applied at an RF field strength of ∼90 kHz. ^13^C chemical shifts were referenced indirectly via the ^1^H carrier frequency, calibrated to the CH2 resonance of solid adamantane at 38.48 ppm (49). For 1D structural and compositional characterization, ^13^C CP spectra of dried planktonic, biofilm, hexadecane interfacial film, and squalene interfacial film samples were each recorded with 4k scans and a 1 s recycle delay.

### Gas Chromatography Mass Spectrometry

Glycosyl composition analysis was performed by GC-MS of O-trimethylsilyl (TMS) methyl glycoside derivatives of the monosaccharides as modified from a method described previously by Coleman et al.(50). Emulsion films were chemically fixed in 2.5% glutaraldehyde in PBS, dialyzed against ddH_2_O (3.5-kDa MWCO, 48 h), and lyophilized. Samples (300-960 µg) were ground using the ceramic bead rupture kit (Omni International), spiked with 20 µg of inositol internal standard, hydrolyzed in 2 M TFA (121 °C, 1 h), methanolized (methanolic 1 M HCl, 80 °C, 16 h), re-N-acetylated with methanol, pyridine, and acetic anhydride, and derivatized with Tri-Sil® (Thermo Scientific,80 °C, 30 min). TMS methyl glycosides were briefly dried under a stream of nitrogen and then dissolved in hexane. The hexane was transferred to a new tube and dried. 120 µL of hexane was added to each sample, and 1 µL was injected into the GS-MS. GC-MS analysis of the TMS residues was performed on an Agilent 7890A GC interfaced to a 5975C MSD, using a Supelco Equity-1 fused silica capillary column (30 m x 0.25 mm ID) employing a temperature gradient and a 50/1 split ratio. Total ion chromatographs (TIC) for each condition, including standards, are presented in *SI Appendix*, Fig. S7-8.

### Data Visualization and Statistical Analysis

All experiments were conducted in triplicate, and standard deviations are shown. Data visualization was performed using DataGraph (Visual Data Tools Inc., V5.5.1), and ANOVA and Tukey post-hoc tests was conducted in Minitab 22 (Minitab, LLC, V22.5.1). Significance was established at *p < 0*.*05* with the following notations “ns”, *, **, ***, and **** describing statistical differences, with p values corresponding to *p > 0*.*05, p < 0*.*05, p < 0*.*01, p < 0*.*001*, and *p < 0*.*0001*, respectively.

## Supporting information

Support Information

## Data Availability Statement

All data are available in the main text, *SI Appendix*, or via KiltHub (doi: 10.1184/R1/33411433). Bacterial strains are available upon request via material transfer agreement.

## Funding

This work was supported by the United States National Science Foundation (NSF) under grant (CAREER Award CMMI - 2144253).

## Acknowledgments

The authors would like to thank Dr. Matthew Parsek (University of Washington) for the PAO1*mucA22* bacterial isolates and Dr. Kevin Alby (University of Pennsylvania) for providing the PASL bacterial isolates. UA acknowledges the high-field NMR infrastructure at the University of Pittsburgh School of Medicine (UPSOM), the Department of Structural Biology, and the National Institutes of Health [grant nos. S10-OD-019995 (to JFC) and S10-OD-025009 (to JFC)]. The authors acknowledge use of the Materials Characterization Facility at Carnegie Mellon University for scanning electron microscopy supported by grant MCF-677785. Additionally, glycosyl compositional analyses were performed in collaboration with the University of Georgia Complex Carbohydrate Research Center, and this work was supported by the U.S. Department of Energy, Office of Science, Basic Energy Sciences, Chemical Sciences, Geosciences and Biosciences Division, under award #DE-SC0015662, and by the National Institute of Health (NIH) R24 grant (R24GM137782).

## Notes

https://doi.org/10.1184/R1/33411433

### Competing Interest Statement

The authors have declared no competing interest.

