## Supplementary material for "Interfacial Confinement Drives Robust Film Formation by *Pseudomonas aeruginosa*": Support Information

*Tagbo H.R. Niepa.

Email: tniepa@andrew.cmu.edu


**This PDF file includes:**

Supporting text

Expanded Materials & Methods

Table S1

Figures S1 to S8

Legends for Movies S1 to S8

SI References

**Other supporting materials for this manuscript include the following:**

Movies S1 to S8

#### Supporting Information Text.

In this supplementary information, we have included expanded methodology and equations underlying the results collected and discussed in the Main Text, bacterial growth kinetics and standard curves relating optical density to viable cell counts for strains PAO1, PAO1*mucA22*, and PASL, applying Gompertz model fitting to measure lag time, maximum growth rate, and growth potential. Interfacial mechanical and rheological properties are established using frequency-dependent dilatational storage and loss moduli alongside shear-rate-dependent viscosity profiles at hexadecane-water and squalene-water interfaces. Visual and mechanical behavior during film compression is documented using pendant drop profile images from 0% to 90% area reduction, accompanied by corresponding supporting videos. Lastly, GC-MS total ion chromatographs provide chemical profiling of trimethylsilyl derivatives, characterizing carbohydrate standards, fatty acids, and sugar residues across different bacterial culture states. For readability, the following notations “ns”, *, **, ***, and **** describe the statistical difference with p values corresponding to $p > 0.05$, $p < 0.05$, $p < 0.01$, $p < 0.001$, and $p < 0.0001$, respectively, and the differences of $p < 0.05$ were considered statistically significant.

#### Expanded Materials & Methods.

***Emulsion Stability Quantification.*** After allowing oil-water suspensions to rotate for 48 hours to allow bacterial interfacial film growth, we calculated the percent of liquid in the vial taken up by the emulsion phase from the heights of each phase, determined with ImageJ Fiji software (Version 2.16.0/1.54p), and the vial radius. This percentage was calculated as per the following equation.

$$Emulsion\ \%\ of\ Total\ Volume = \frac{Emulsion\ Phase\ Volume}{Total\ Liquid\ Volume} * 100\% \qquad \text{Eq. S1}$$

***Pendant Drop Tensiometry and Dilatational Interfacial Rheology.*** Interfacial tension was calculated via drop shape analysis, which fits the droplet profile to the following augmented Young-Laplace equation.

$$\gamma = \frac{\Delta\rho g R_0}{\beta} \qquad \text{Eq. S2}$$

Where $\gamma$ is the interfacial tension (mN/m), $R_0$ is the radius of curvature at the drop apex, $\Delta\rho$ is the density difference between the oil and aqueous phase, $g$ is gravitational acceleration, and $\beta$ is a shape factor defined through the Young-Laplace equation expressed as three dimensionless first-order equations (1).

Dilatational interfacial rheology was used to assess the viscoelastic properties of the films formed by bacterial adsorption and EPS secretion at oil-water interfaces. Volume oscillations and their resulting change in interfacial tension were recorded and used to calculate the storage (E’) and loss (E’’) moduli, which quantify the film’s mechanical resistance to interfacial formation. Calculations are done using the Attension Theta Flow Optical Tensiometer (Biolin Scientific) and the following equations (1, 2).

$$|\mathrm{E}| = A\frac{d\gamma}{dA} \qquad \text{Eq. S3}$$

$$\mathrm{E}' = |\mathrm{E}|\cos\delta \qquad \text{Eq. S4}$$

$$E'' = |E| \sin \delta \qquad \text{Eq. S5}$$

Where $|E|$ is surface elasticity modulus (mN/m), A is surface area ($m^2$), and $\delta$ is the phase angle (°) between the applied oscillatory strain and the resulting stress response.

***Scanning Electron Microscopy.*** SEM imaging of the bacteria and films was used to analyze phenotypic differences in films. Planktonic cells were grown in liquid culture, then washed three times in NaCl before being prepared for imaging. Biofilm samples were grown from a bacterial lawn placed on LB-agar plates and incubated for 48 hours before being gently scraped off and prepared for imaging. Emulsion films were collected as described above. Samples were fixed in a mixture of 4% paraformaldehyde and 0.1% glutaraldehyde in Phosphate Buffered Saline (PBS) overnight. After rinsing with PBS (3 times, 15 mins each), samples were post-fixed with 1% osmium tetroxide (Electron Microscopy Sciences) for 1 hour. Following fixation, hexadecane samples were dehydrated through a graded ethanol series (30%, 50%, 70%, 90%, 100%) for 5 minutes at each step. Squalene interfacial films were observed to have residual oil left in the matrix, which can distort SEM images (3). To remove the residual oil, additional steps were added for this condition. Notably, after ethanol dehydration (10 min each with three 100% washes for squalene samples), a 100% isopropyl alcohol wash was performed for 10 min. Squalene is slightly soluble in IPA (4), and therefore this step helps reduce residual squalene deposits in the sample. Additionally, all samples were treated with hexamethyldisilane (HMDS, Sigma-Aldrich) for chemical drying. Samples were then deposited onto titanium coupons and dried overnight in a fume hood. Samples were mounted onto SEM stubs using carbon tape and sputter-coated with a ~4 nm layer of platinum to enhance conductivity. Imaging was performed using a Tescan Mira 3 SEM at an accelerating voltage of 5 kV.

***Bulk Rheology.*** Oscillatory amplitude sweeps were conducted over strain amplitudes from 0.1% to 100% at 1 rad/s to quantify bulk storage (G’) and loss (G’’) moduli using the equations below (5). Additionally, steady shear flow curves were measured at shear rates from 0.1 to 500 1/s to determine viscosity and assess flow behavior (5).

$$\gamma(t) = \gamma_A \sin \omega t \qquad \text{Eq. S6}$$

$$\tau(t) = \tau_A \sin(\omega t + \delta) \qquad \text{Eq. S7}$$

$$G' = \frac{\tau_A}{\gamma_A} \cos \delta \qquad \text{Eq. S8}$$

$$G'' = \frac{\tau_A}{\gamma_A} \sin \delta \qquad \text{Eq. S9}$$

Where $\gamma(t)$ is the applied strain (dimensionless), $\tau(t)$ is the resulting shear stress (Pa). $\gamma_A$ (dimensionless) and $\tau_A$ (Pa) are the strain amplitude and shear stress amplitude, respectively. $\omega$ is the angular frequency (rad/s), t is time (s), and $\delta$ is the phase angle between the applied oscillatory strain and the resulting stress response (°).

***Gas Chromatography Mass Spectrometry.*** Glycosyl compositional analysis was performed on the samples to determine the relative amounts of sugar residues present in each film. Emulsion films were collected as described above with washing steps using PBS. Collected samples were chemically fixed and stored in a fridge in a 2.5% glutaraldehyde solution in PBS until analysis. To remove glutaraldehyde before analysis, the samples were each transferred into 3.5-kDa MWCO tubing (Spectrum) and dialyzed against dd water for 2 days with 6 water changes. The dialyzed samples were lyophilized.

Glycosyl composition analysis was performed by gas chromatography-mass spectrometry (GC-MS) of the O-trimethylsilyl (TMS) methyl glycoside derivatives of the monosaccharides as modified from a method described previously by Coleman et al. (6). To increase the yield of glycosyl residues from the samples, each sample was ground using the ceramic bead rupture kit (Omni International). An aliquot of 300-960 µg of each ground powder was weighed and transferred into a glass screw-top tube, and 20 µg of inositol was added as an internal standard. In brief, each sample was lyophilized, then heated in 2 M TFA at 121 °C for 1 h, and finally dried under a stream of nitrogen. The samples were methanolized with methanolic 1 M HCl for 16 h at 80 °C. After cooling and removal of the solvent, the samples were re-N-acetylated with methanol, pyridine, and acetic anhydride and dried again. Each sample was then derivatized with Tri-Sil® (Thermo Scientific) at 80 °C for 30 min. The TMS methyl glycosides were briefly dried under a stream of nitrogen and then dissolved in hexane. The hexane was transferred to a new tube and dried. 120 µL of hexane was added to each sample, and 1 µL was injected into the GS-MS. GC-MS analysis of the TMS residues was performed on an Agilent 7890A GC interfaced to a 5975C MSD, using a Supelco Equity-1 fused silica capillary column (30 m x 0.25 mm ID) employing a temperature gradient as shown in Table 1 and at a 50/1 split mode.

**Table S1.** GC temperature program for TMS glycosyl composition analysis.

| | Rate (°C/min) | Value (°C) | Hold Time (min) |
|---|---|---|---|
| Initial | | 80 | 2 |
| Ramp1 | 20 | 140 | 2 |
| Ramp2 | 2 | 200 | 0 |
| Ramp3 | 30 | 250 | 5 |

### Figures

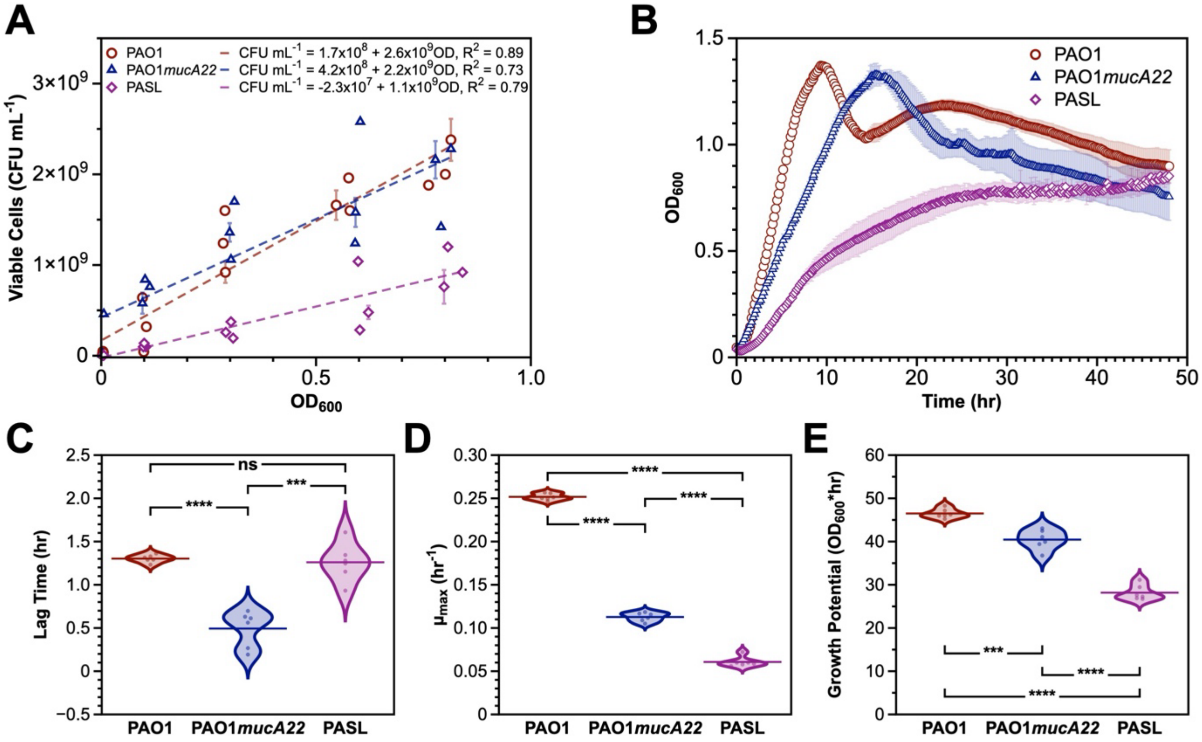



**Fig. S1.** Growth curves and standard curves of PAO1, PAO1*mucA22*, and PASL. (*A*) Standard curves relating optical density at 600nm (OD600) to colony-forming units (CFU) per milliliter of bacterial suspension (n=15). (*B*) Growth curve for each bacterial strain in LB broth, characterizing growth kinetics through OD600 measurements every 10 minutes over 48 hours (n=6). (*C-E*) Analysis of growth curves conducted with RStudio. Each curve was fitted with a Gompertz model equation to determine the (*C*) lag time and the (*D*) maximum growth rate ($μ_{max}$), while the (*E*) area under the curve, or growth potential, was integrated from the raw data. Error bars, mean ± s.d.

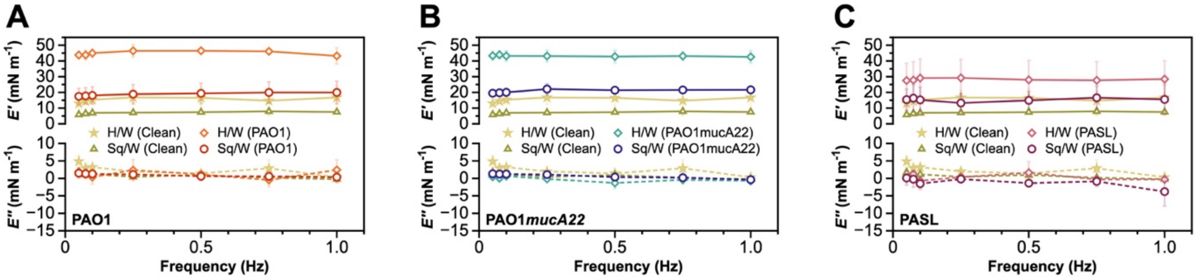


**Fig. S2.** Frequency dependence of dilatational moduli. Storage ($E'$) and loss ($E''$) moduli of the interfacial films formed by (*A*) PAO1, (*B*) PAO1*mucA22*, and (*C*) PASL at both hexadecane (H/W) and squalene (Sq/W) interfaces (n=3). Additionally, the clean interfacial conditions (H/W (Clean) and Sq/W (Clean)) represent a bacteria-free condition with only salt present in the aqueous phase. Error bars, mean ± s.d.

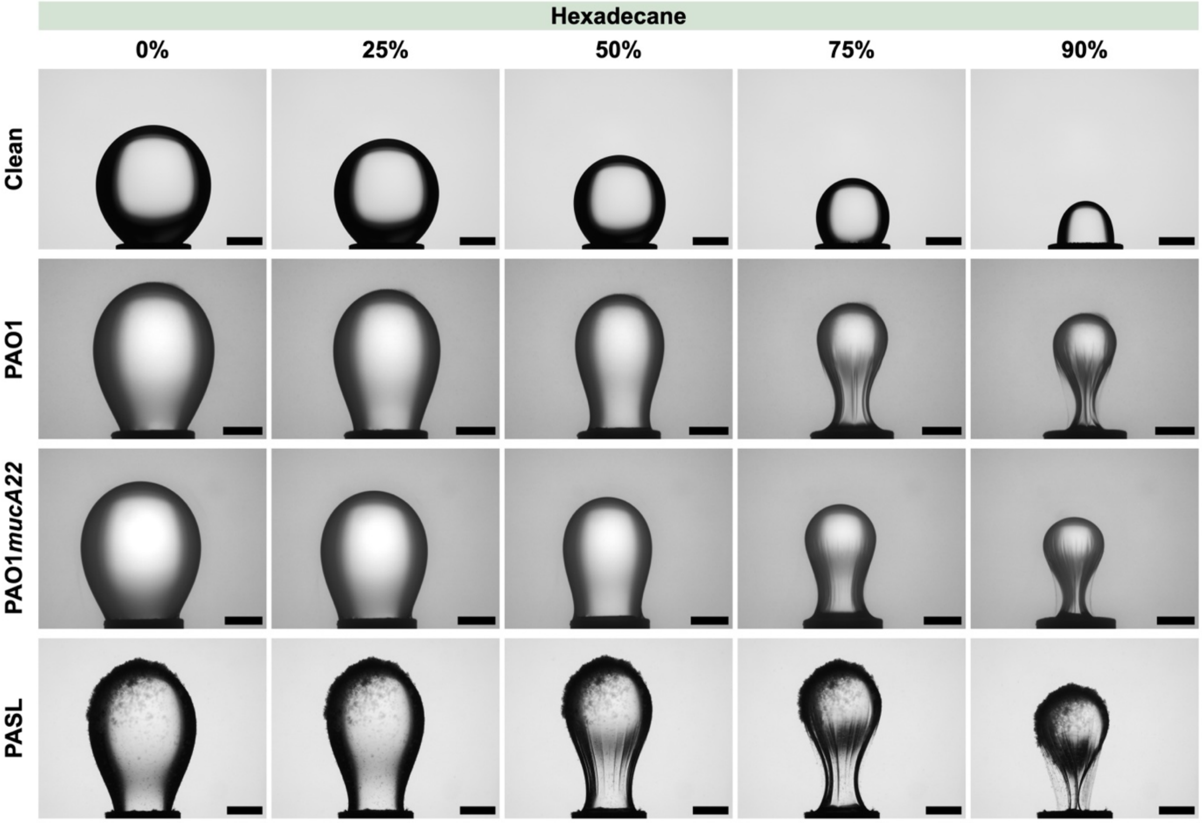



**Fig. S3.** Representative images of the compression profile of bacterial films formed on hexadecane pendant drops. Images show approximate compression profiles for the clean interface between 0 and 90 % compression and for each PAO1, PAO1*mucA22*, and PASL after allowing film formation for 24 hours, as well as a clean interface with no bacteria present. SB: 1mm.

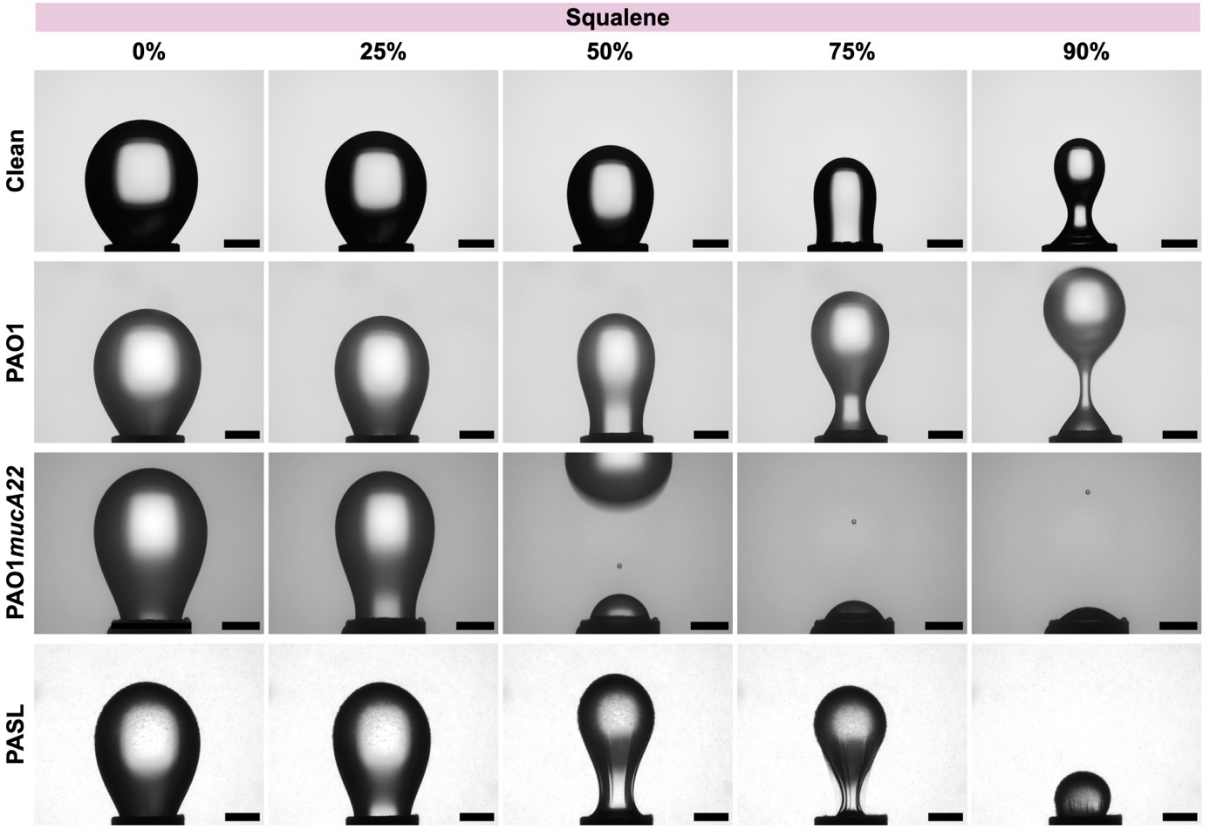


**Fig. S4.** Representative images of the compression profile of bacterial films formed on squalene pendant drops. Images show approximate compression profiles for the clean interface between 0 and 90 % compression and for each PAO1, PAO1*mucA22*, and PASL after allowing film formation for 24 hours, as well as a clean interface with no bacteria present. SB: 1mm.

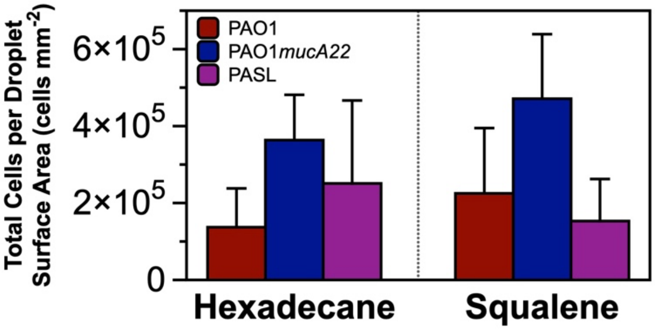


**Fig. S5.** Surface coverage of emulsion droplet. Total number of cells per emulsion droplet surface area, given in cells/mm2, for PAO1, PAO1*mucA22*, and PASL at hexadecane and squalene interfaces (n=3). Error bars, mean + s.d.

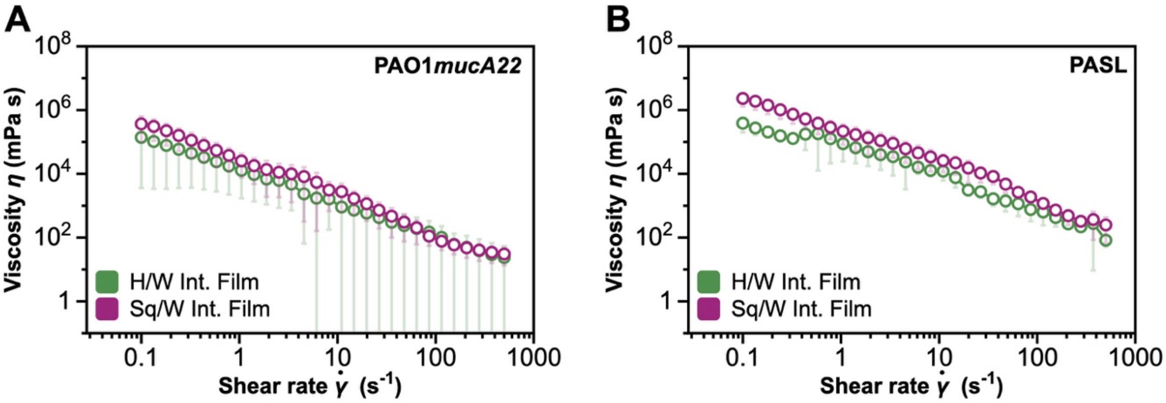


**Fig. S6.** Viscosity of PAO1*mucA22* and PASL interfacial films. Viscosity measurements are determined by Anton Paar RheoCompass software from shear stress and shear rate measurements for (*A*) PAO1mucA22 and (*B*) PASL interfacial films (Int. Film) collected after 48 hours of incubation and rotation in the presence of hexadecane (H/W) and squalene (Sq/W).

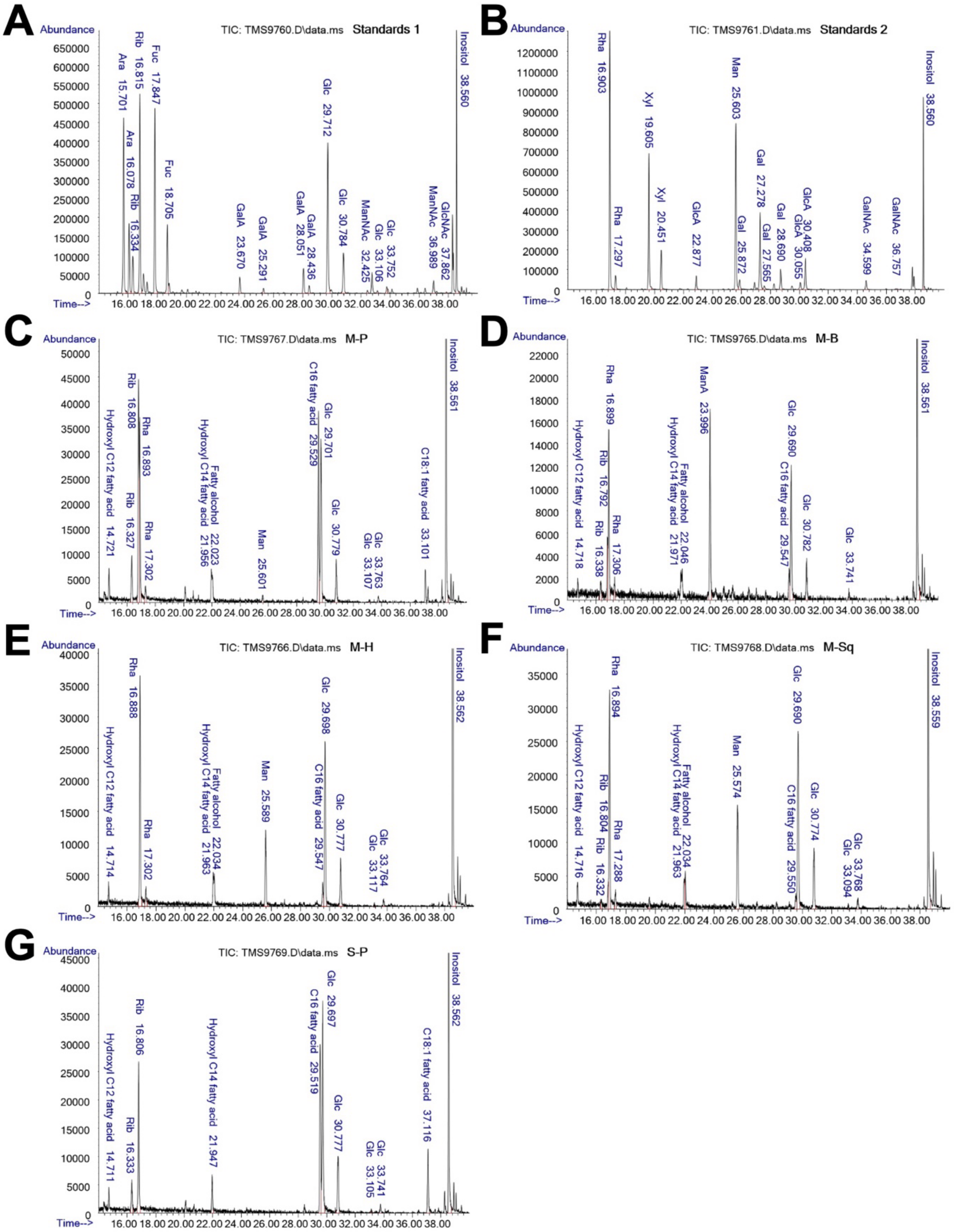


**Fig. S7.** Total ion chromatograms for the TMS residues acquired from GC-MS (Batch 1). Samples in this batch included (*A and B*) standards, (*C-F*) PAO1*mucA22* (*C*, M-P) planktonic cells, (*D*, M-B)

surface-attached biofilm, (*E*, M-H) hexadecane interfacial film, and (*F*, M-Sq) squalene interfacial film, as well as (*G*, S-P) PASL planktonic cells. Unlabeled peaks are non-carbohydrate components or partially derivatized carbohydrates.

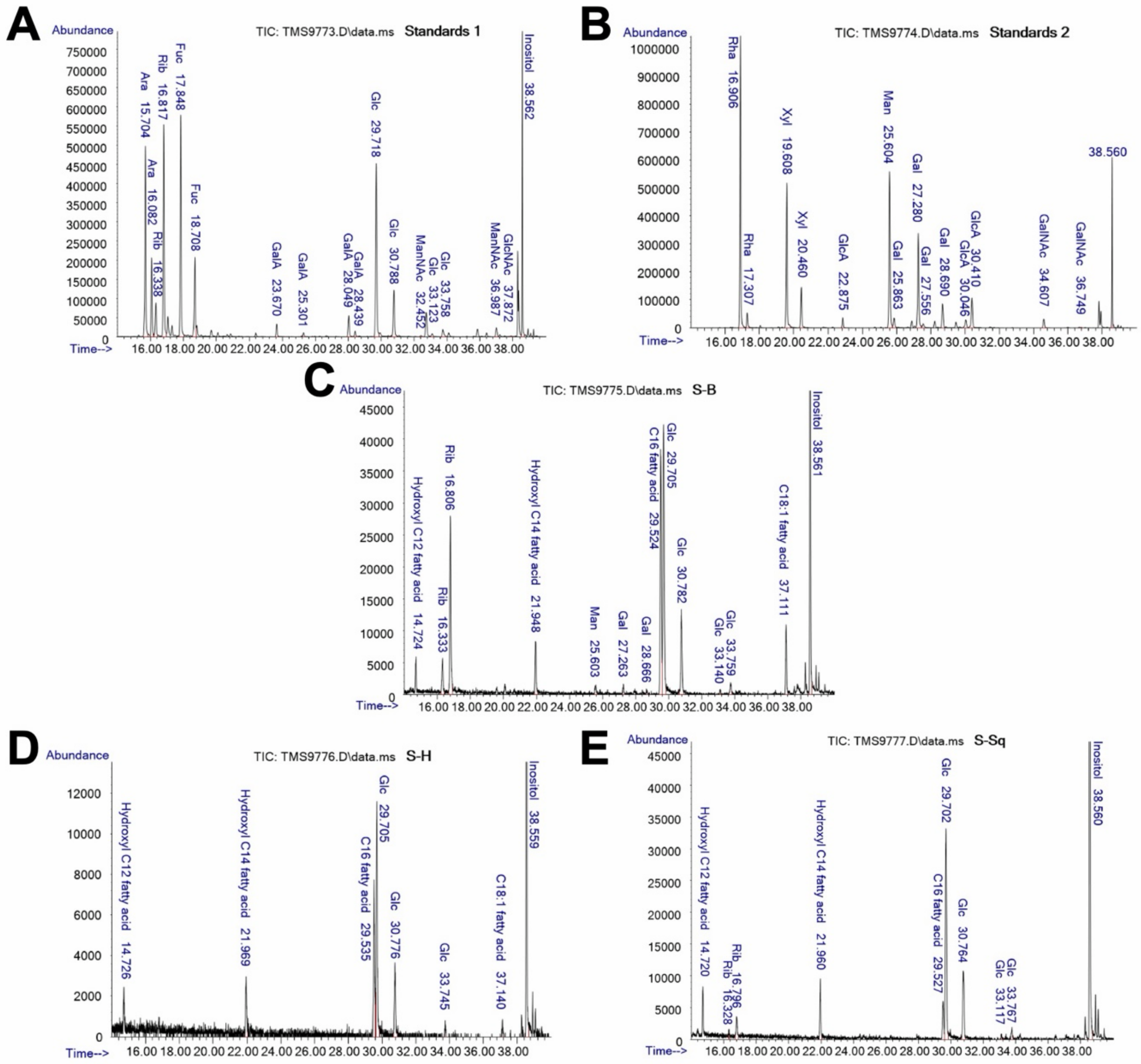


**Fig. S8.** Total ion chromatograms for the TMS residues acquired from GC-MS (Batch 2). Samples in this batch included (*A and B*) standards, (*C-E*) PASL (*C*, S-B) surface-attached biofilm, (*D*, S-H) hexadecane interfacial film, and (*E*, S-Sq) squalene interfacial film. Unlabeled peaks are non-carbohydrate components or partially derivatized carbohydrates.

**Movie S1 (separate file).** *Clean Hexadecane Pendant Drop Compression.* Clean (no bacteria present) hexadecane-145mM NaCl interfacial film produced over 24 hours being compressed. SB: 1mm.

**Movie S2 (separate file).** *Clean Squalene Pendant Drop Compression.* Clean (no bacteria present) squalene-145mM NaCl interfacial film produced over 24 hours being compressed. SB: 1mm.

**Movie S3 (separate file).** *PAO1 Hexadecane Pendant Drop Compression.* Resulting interfacial film from exposing PAO1 suspended in 145mM NaCl to hexadecane for 24 hours being compressed. SB: 1mm.

**Movie S4 (separate file).** *PAO1 Squalene Pendant Drop Compression.* Resulting interfacial film from exposing PAO1 suspended in 145mM NaCl to squalene for 24 hours being compressed. SB: 1mm.

**Movie S5** (**separate file).** *PAO1mucA22 Hexadecane Pendant Drop Compression.* Resulting interfacial film from exposing PAO1mucA22 suspended in 145mM NaCl to hexadecane for 24 hours being compressed. SB: 1mm.

**Movie S6 (separate file).** *PAO1mucA22 Squalene Pendant Drop Compression.* Resulting interfacial film from exposing PAO1mucA22 suspended in 145mM NaCl to squalene for 24 hours being compressed. SB: 1mm.

**Movie S7 (separate file).** *PASL Hexadecane Pendant Drop Compression.* Resulting interfacial film from exposing PASL suspended in 145mM NaCl to hexadecane for 24 hours being compressed. SB: 1mm.

**Movie S8 (separate file).** *PASL Squalene Pendant Drop Compression.* Resulting interfacial film from exposing PASL suspended in 145mM NaCl to squalene for 24 hours being compressed. SB: 1mm.
